# Trapiche: Biome classification of metagenomic datasets using text and taxonomic profiles

**DOI:** 10.64898/2026.12.14.773876

**Authors:** Santiago Sanchez, Alexandra Camicia, Martin Beracochea, Lorna J. Richardson, Robert D. Finn

## Abstract

Accurate biome annotation is essential to discover, integrate, and reuse metagenomic datasets, yet this metadata often remains incomplete or inconsistent in public repositories. Tools that infer biomes from microbial composition alone can be misled, because distinct environments may host similar communities. We present Trapiche, a framework that predicts biome lineages by combining taxonomic profiles with free text from study and sample descriptions. A language model fine-tuned on metagenomic study descriptions provides high-level biome predictions, which guide a neural network trained on Comm2Vec, our vector representation of microbial communities, to resolve more specific biomes. On an independent benchmark of 4,459 samples from 87 studies, Trapiche achieved an F1 score of 0.80, compared with 0.54 using taxonomy alone and 0.45 for the composition-based classifier EXPERT. Applied to MGnify studies annotated only at the broadest ecosystem level, Trapiche assigned refined biome labels to 21,990 samples, 79.1% of them with a confident score, with the largest gain for human skin. Trapiche uses the GOLD ecosystem classification and is open source. By combining study context with community composition, Trapiche supports more detailed and consistent biome annotation in public metagenomic resources.

## Introduction

Metagenomic approaches have transformed how we study microbial life. By analysing all the genetic material directly from environmental samples, researchers can explore entire microbial communities rather than individual organisms. This community-level perspective reveals patterns of taxonomic composition, diversity, and molecular functions that shape ecosystems and influence human, animal, and environmental health (1). However, to reuse this data and compare datasets between studies, accurate sample biome annotation is essential. A biome describes a well-defined habitat with distinct physico-chemical properties (or ecological niche) that is occupied by a characteristic microbial community (2). This key sample metadata allows datasets to be reliably discovered, integrated, and reused across studies, enabling meta-analysis across datasets. Despite the importance of this metadata, this and other sample and experimental metadata often remains incomplete or inconsistent in life-science public repositories (3). As resources such as MGnify (4) and IMG/M (5) continue to grow rapidly, automating biome annotation has become necessary.

Tools exist that infer biomes from metagenomic features. For instance, ONN4MST (6) uses taxonomic composition, whereas DeepToA (7) relies on taxonomic and functional profiles. ONN4MST’s successor, EXPERT (8), provides an updated general model of MGnify biomes and can adapt it to new contexts through transfer learning. Microbiome foundation models such as MGM can also be fine-tuned to predict MGnify biome lineages (9). These methods are based on the well-supported assumption that microbial community structure reflects environmental conditions, allowing biome inference through model generalisation. But composition alone can be misleading. Two samples may share nearly identical microbial profiles yet come from distinct environments, such as a human hand and a mobile phone (10). The differences in experimental design and the changing nature of microbial communities make biome prediction difficult, and the challenge is even greater for understudied biomes, where baseline community profiles are unknown. Text has also been used on its own, for example to assign GOLD biomes from publications linked to MGnify studies (11) or to re-annotate sample metadata with large language models (12). To our knowledge, no available tool combines community composition with the free-text descriptions submitted alongside the sequence data.

We developed Trapiche to overcome these challenges. Trapiche integrates both metagenomic and contextual information to predict biome lineages. It combines taxonomic profiles with free text from study and sample descriptions, producing contextualised predictions. Using Trapiche to improve the accuracy and depth of biome lineage annotation strengthens the reusability of metagenomic data and contributes to a more complete, interpretable view of microbial diversity.

## Results

### Design and integration of the Trapiche multi-source framework

Free text associated with metagenomic submissions can contain valuable information about sample origin, often absent in the structured metadata. For example, most studies (BioProjects) in the International Nucleotide Sequence Database Collaboration (INSDC) (21) include a short study description that often contains clues about the experimental design and environmental origin of the samples. We exploited this information to train and test multi-label biome classifiers using general-domain models such as BERT (22), life-science–specific models such as PubMedBERT (23), and fine-tuned models with metagenomic study descriptions. We evaluated the performance on two datasets, one called ‘*single biome’* in which each study description refers to samples from one biome (with different studies covering different biomes), and ‘*multiple biomes’* in which each description combines two studies from different biomes. Model performance improved consistently with increasing domain-specific refinement, with metagenomic-adapted models achieving the highest F1 scores and precision across both evaluation sets (Figure 1a and Supplementary Figure 1). The improvement was more pronounced for the multiple biome dataset, where F1 increased by 0.246 compared with the general-domain model, versus 0.039 for the single-biome set. These results demonstrate that domain-specific fine-tuning is key for accurate biome classification from text, particularly when study descriptions involve multiple biomes.

**Figure 1.**
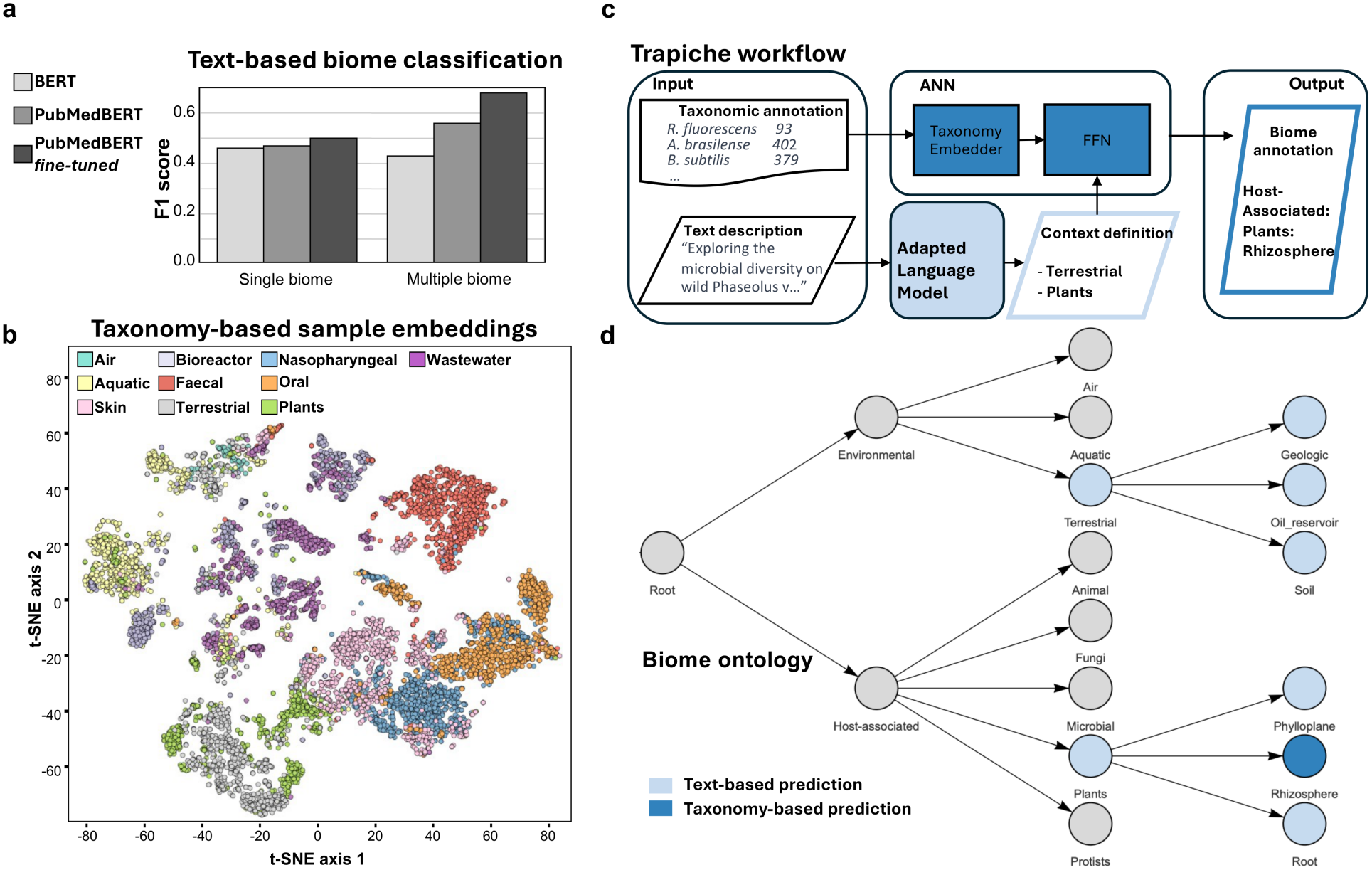
Overview of the Trapiche workflow and biome annotation strategy. **(a)** F1 scores of adapted language models for the biome classification. Progressive fine-tuning improves model performance, with general-domain models underperforming compared with life-science–specific and metagenomic fine-tuned versions. On the *single biome* dataset (115 real study descriptions, each describing one biome), BERT, PubMedBERT, and PubMedBERT fine-tuned models achieved F1 scores of 0.465, 0.471, and 0.504, respectively. On the *multiple biome* evaluation set (74 synthetic study descriptions, each combining two studies from different biomes), the same models achieved F1 scores of 0.429, 0.564, and 0.675, respectively. **(b)** Two-dimensional t-SNE projection of taxonomy-based sample embeddings coloured by biome classification. Each point represents a metagenomic sample positioned within the continuous biome space. The plot includes 1,000 randomly selected samples (and their associated taxonomic inferences) from the MGnify metagenomic datasets. Distinct clusters correspond to biome-specific taxonomic signatures, illustrating the ability of the embedding model to capture taxonomic compositional structure. **(c)** Schematic representation of the Trapiche framework. The model integrates two complementary inputs, taxonomic annotation files and associated text descriptions. The textual information is processed through an adapted Large Language Model (LLM) to infer the environmental or host-related context of the sample, while taxonomic profiles are embedded and analysed through a feed-forward neural network (FFN). The integration of contextual and compositional information enables refined, fine-grained biome annotation. **(d)** Simplified representation of the biome ontology used for classification. This illustrative subset retains the hierarchical relationships of the original ontology but has been streamlined for clarity. The LLM provides an initial contextual classification (e.g., *terrestrial*, *plant-associated*), which guides the FFN-based taxonomy model to resolve more specific biomes (e.g., *Host-associated:Plants:Rhizosphere*).

However, textual information typically lacks the resolution needed for precise sample-level predictions. To address this we developed a vector representation of taxonomy at the sample level to complement text prediction with microbial community composition information. Our method, called Comm2Vec, captures the taxonomic structure into a continuous vector space. This transformation reduced the dimensionality while preserving community composition relevant to biome identity. A t-SNE projection of Comm2Vec embeddings (Figure 1b) revealed distinct biome-specific clusters, showing that the model effectively represents compositional similarity among microbial communities. When used to train a feed-forward neural network for multiclass classification, Comm2Vec embeddings improved the predictive performance compared with one-hot encoding, yielding higher F1 scores on an independent test set (Supplementary Figure 2). These findings demonstrate that Comm2Vec captures meaningful compositional patterns that enhance biome prediction.

The final integrated framework, called Trapiche, combines both textual and taxonomic evidence to generate refined biome annotations (Figure 1c). For each sample, the model processes both the text description and its taxonomic profile. The adapted language model provides high-level biome predictions, such as *plants* or *terrestrial*, which guide the taxonomy-based neural network to resolve more specific classifications, for example *Host-associated:Plants:Rhizosphere*. Trapiche classifies samples into GOLD ecosystem categories (24) and supports MGnify taxonomic formats, enabling large-scale analysis of public datasets. The tool is publicly available at https://github.com/Finn-Lab/trapiche.

### Integrating textual and taxonomic evidence improves biome classification accuracy

To understand the benefit of integrating textual and taxonomic information as implemented in Trapiche, we evaluated the performance of Trapiche (run only on taxonomy and with text and taxonomy) on a curated dataset consisting of 4,459 samples from 87 studies pertaining to a wide range of biomes. We evaluated how well each method predicts biomes at the Ecosystem Category and Ecosystem Type levels of the GOLD classification (e.g. *Humans and Digestive system*, respectively), which we consider the minimum meaningful depth of annotation. Together, these levels distinguish both host and body site, or medium and habitat, separating ecologically distinct biomes such as human gut and skin, or marine and freshwater. Trapiche predictions based only on taxonomic composition frequently misclassified samples at either the Category or Type level; among all false-positive predictions (precision 0.64, Figure 2b), 52.3% correctly matched one of the two hierarchical levels but failed to resolve the other. Aquatic samples, for example, were often assigned to incorrect Ecosystem Types, while engineered environments were sometimes placed into unrelated Ecosystem Categories such as freshwater or plant-associated biomes (Figure 2a, left). These errors highlight the limitations of relying exclusively on taxonomic data, which can conflate ecologically distinct environments with overlapping microbial communities.

**Figure 2.**
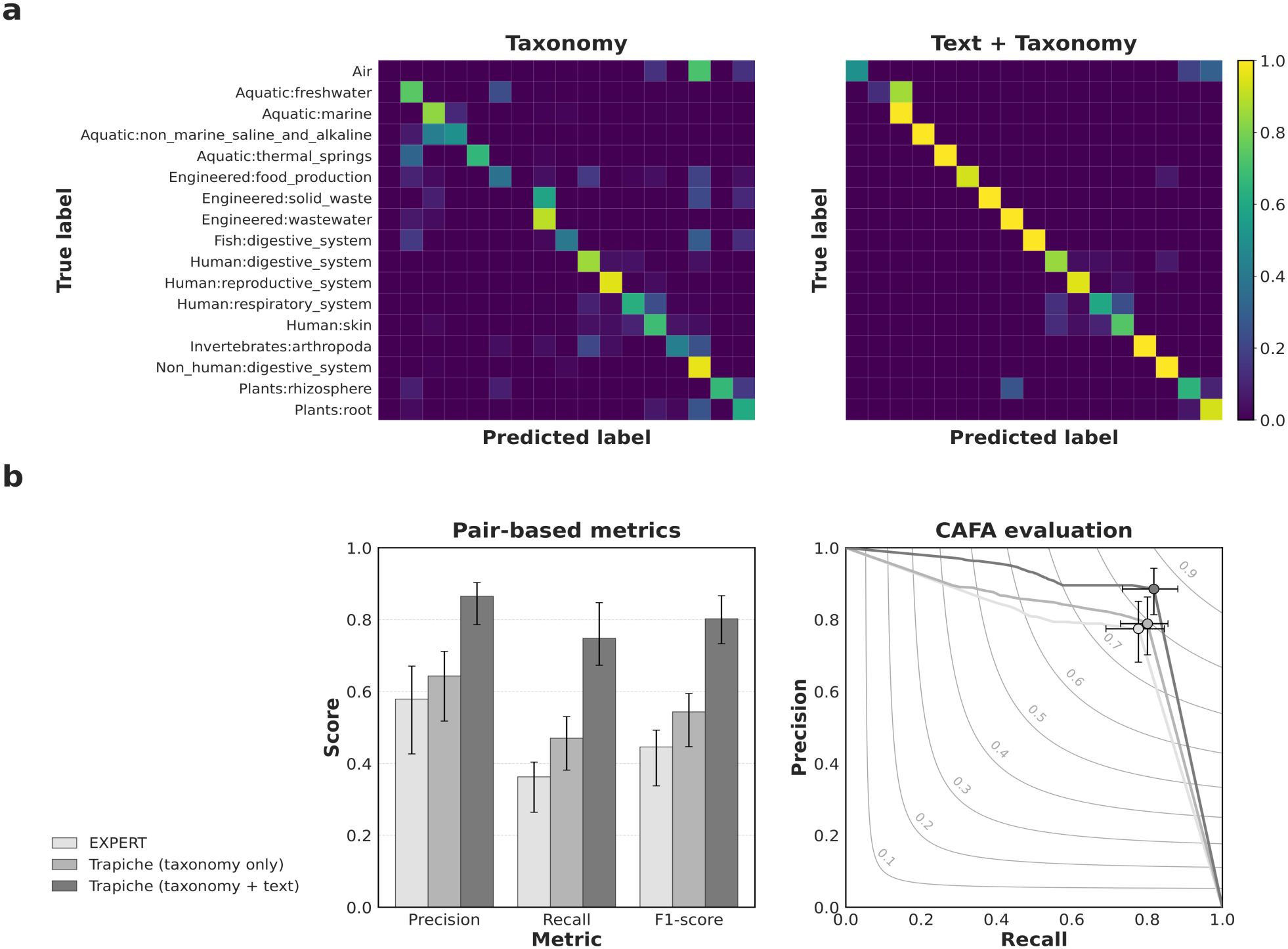
Evaluation of Trapiche multi-source method. **(a)** Normalised confusion matrices comparing the performance of Trapiche when using only taxonomic features (left) and when combining textual and taxonomic information (right), on the 4,459 samples of the pair-based evaluation. Both axes represent identical biome categories; x-axis labels are omitted for clarity and are identical to the y-axis labels shown. Incorporation of textual context through the adapted language model enhances classification accuracy, particularly for biomes associated with engineered environments, which are often misclassified when relying solely on taxonomic composition. **(b)** Comparative performance of Trapiche (taxonomy-only and full configurations) and EXPERT on the independent benchmark. The left panel reports pair-based (*Ecosystem Category* and *Ecosystem Type* in the GOLD ecosystem classification) macro-averaged precision, recall and F1 score: EXPERT 0.58 (95% CI 0.43–0.67), 0.36 (0.26–0.40) and 0.45 (0.34–0.49); Trapiche (Taxonomy) 0.64 (0.52–0.71), 0.47 (0.38–0.53) and 0.54 (0.45–0.59); Trapiche (Taxonomy + Text) 0.87 (0.79–0.90), 0.75 (0.67–0.85) and 0.80 (0.73–0.87). The right panel presents precision–recall curves computed under the CAFA evaluation framework, with points marking precision and recall at Fmax: EXPERT 0.77 (0.68–0.85), 0.78 (0.69–0.85), Fmax 0.78 (0.69–0.85); Trapiche (Taxonomy) 0.79 (0.70–0.86), 0.80 (0.73–0.86), Fmax 0.79 (0.72–0.86); Trapiche (Taxonomy + Text) 0.89 (0.81–0.94), 0.82 (0.73–0.88), Fmax 0.85 (0.77–0.91). Curved grey lines are F1-score isolines. Error bars and crosses show 95% confidence intervals from 1,000 study-level bootstrap replicates. All methods were evaluated on the same samples, namely 4,459 samples from 87 studies for the pair-based metrics and 5,244 samples from 91 studies for the CAFA evaluation. The support for each biome pair (number of samples, number of studies) is as follows: Air: (32, 4); Aquatic:freshwater: (189, 3); Aquatic:marine: (439, 8); Aquatic:non_marine_saline_and_alkaline: (29, 5); Aquatic:thermal_springs: (66, 4); Engineered:food_production: (183, 8); Engineered:solid_waste: (78, 5); Engineered:wastewater: (45, 7); Fish:digestive_system: (75, 4); Human:digestive_system: (673, 12); Human:reproductive_system: (660, 5); Human:respiratory_system: (1083, 5); Human:skin: (510, 5); Invertebrates:arthropoda: (60, 4); Non_human:digestive_system: (103, 2); Plants:rhizosphere: (57, 4); Plants:root: (177, 3). Because one study can contribute samples to more than one biome pair, the per-pair study counts sum to 88, which is more than the 87 unique studies.

Classification accuracy improved across all the major biome categories evaluated (Figure 2a, right) when textual context was incorporated through the refined language model. The combined model correctly identified classes that were previously missed by taxonomy-only predictions, including air and solid-waste samples. This improvement demonstrates that contextual cues from study descriptions provide critical information that complements microbial composition, allowing Trapiche to distinguish environments with similar taxonomic compositions but different ecological or experimental settings.

We next compared Trapiche with EXPERT, the most recent released tool we identified that predicts biomes in the GOLD-derived classification used by MGnify (see Methods for the selection criteria). EXPERT infers biomes from taxonomic composition alone, so the direct comparison is with Trapiche’s taxonomy-only configuration. On the biome-pair metric, taxonomy-only Trapiche reached an F1 score of 0.54 (95% CI 0.45–0.59), compared with 0.45 (0.34–0.49) for EXPERT, a difference of 0.10 (0.03–0.19; P = 0.006) driven by recall (Figure 2b, left; Supplementary Figure 4). Adding text raised F1 to 0.80 (0.73–0.87), 0.26 (0.20–0.36) above taxonomy alone and 0.36 (0.29–0.49) above EXPERT (both P < 0.001). Under the Critical Assessment of Function Annotation (CAFA) evaluation framework (20), which scores predictions across the whole ecosystem classification graph, the methods were closer (Figure 2b, right), with Fmax of 0.78 (0.69–0.85) for EXPERT, 0.79 (0.72–0.86) for taxonomy-only Trapiche and 0.85 (0.77–0.91) for full Trapiche. Only full Trapiche was clearly better than EXPERT (difference 0.07, 0.02–0.14; P = 0.01). EXPERT’s predecessor ONN4MST gave equivalent results (biome-pair F1 0.42, 0.32–0.47; CAFA Fmax 0.77, 0.69–0.84; no difference from EXPERT on either metric), and Trapiche’s advantages over it were the same (Supplementary Table 2). Composition alone therefore gives similar hierarchical accuracy across tools. Text and taxonomy contribute in different ways. With text alone, Trapiche reached a CAFA Fmax of 0.85 (0.79–0.90), equal to the full model, but a biome-pair F1 of only 0.60 (0.51–0.68), because most text predictions stop above the *Ecosystem Type*. Adding taxonomy raised biome-pair recall from 0.45 to 0.75 and F1 by 0.20 (0.13–0.28; P < 0.001; Supplementary Table 2). Text thus sets the broad context, which drives the hierarchical score, and taxonomy resolves the specific biome. Confidence intervals and P values are from a study-level bootstrap (Methods; Supplementary Table 2).

Trapiche’s computational cost sits between the two composition-based tools (Supplementary Table 1). On the 6,050 samples with taxonomic profiles, EXPERT ran in 74 s of total wall time with 3.4 GiB peak memory. Trapiche, which runs a language model in addition to its taxonomy model, took 4.5 min (0.075 h) in a single job with 34.0 GiB peak memory, on the same node type as EXPERT. ONN4MST required 27 jobs and 7.46 h on other node types, so its timing is indicative. Trapiche’s run time grew linearly with input size (37 s plus 0.063 s per sample on one core; R^2^ = 0.999), while its peak memory stayed at 33–34 GiB from 1 to 6,050 samples (Supplementary Table 1).

### Trapiche refines biome labels across metagenomic studies

In MGnify, when a study contains samples from multiple biomes, historically the study was labelled to the lowest common ancestor in the GOLD classification due to minimal human curation resources. As such, there are many studies in MGnify that are annotated at the *Ecosystem* level (*e.g.* host-associated) in the GOLD classification. We applied Trapiche (v1.1.3, which gives the same predictions as v1.1.5; see Methods) to all metagenomic studies in MGnify (as of September 2026) that had been annotated only to the *Ecosystem* level (*e.g.* host-associated), with the view of obtaining sample level biome annotation. Trapiche predicted refined biome labels for 21,990 samples (97.3% of the 22,603 samples in these 69 studies), of which 17,398 (79.1%) received a confident prediction (score ≥ 0.01; see Methods), covering a wide range of habitats (Figure 3b). The distribution of confidently predicted biomes was dominated by human skin (32.5% of samples), freshwater (16.8%), marine (8.5%), mammal digestive system (7.5%), and human digestive system (7.1%).

**Figure 3.**
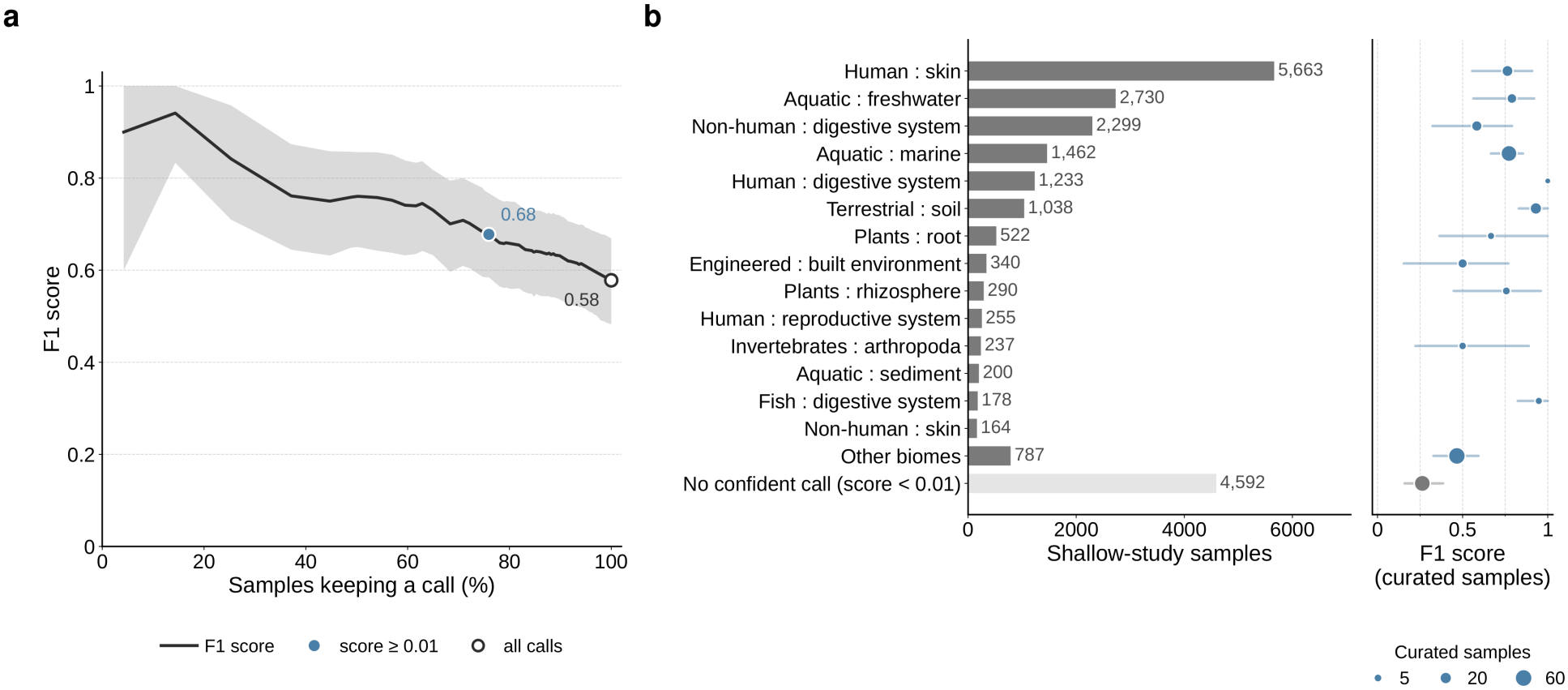
Classification performance of Trapiche across a re-annotated metagenomic dataset. **(a)** F1 score of Trapiche predictions for 237 manually curated samples, scored on the *Ecosystem Category* and *Ecosystem Type* pairs used in Figure 2a (*e.g.* Human: digestive system), as predictions below an increasing score threshold are discarded. For each sample, precision is the fraction of predicted pair terms that match the curated biome and recall is the fraction of curated pair terms that are predicted, with the *Ecosystem Type* counted only when the *Ecosystem Category* matches; F1 is the harmonic mean of precision and recall averaged over the samples that keep a prediction. The x-axis shows the percentage of samples that keep a prediction. The open circle marks all predictions, and the filled circle marks a score threshold of 0.01, used to define confident predictions. The shaded band shows 95% confidence intervals from 1,000 study-level bootstrap replicates (60 studies). **(b)** Distribution of confident Trapiche predictions (score ≥ 0.01) across the biome pairs of Figure 2a for the 21,990 re-annotated MGnify samples, 17,398 (79.1%) of which received a confident prediction (left). Pairs with fewer than 100 samples or no curated sample, and predictions that stop above the pair level, are grouped as other biomes (787 samples), and the 4,592 samples without a confident prediction are shown in a separate bar. For each pair, the right panel shows the F1 score on the manually curated samples, defined as in (a), where precision is averaged over the curated confident predictions in that pair and recall over the curated confident samples labelled with it. Bars show 95% confidence intervals from 1,000 bootstrap replicates of curated samples, which treat samples as independent. Three pairs (human reproductive system, sediment and non-human skin) have no F1 score. Trapiche predicted them for some curated samples (one, five and three, respectively), but no curated sample carried these labels, so recall, and therefore F1, cannot be calculated for them; their bars are shown. The point for other biomes pools their curated samples, and the grey point shows the F1 score of the curated predictions below the threshold. Point size reflects the number of curated samples predicted in or labelled with each row, which, given as samples/studies, is: human skin, 20/5; freshwater, 14/5; non-human digestive system, 17/6; marine, 56/19; human digestive system, 2/2; soil, 23/9; plant root, 5/3; built environment, 12/5; rhizosphere, 7/3; human reproductive system, 1/1; arthropoda, 6/2; sediment, 5/5; fish digestive system, 5/2; non-human skin, 3/2; other biomes, 64/26; and no confident call, 57/27.

We manually curated 281 samples from 63 studies (up to five samples per study) to assess the reliability of these predictions. Of the 267 curated samples (60 studies) covered by the re-annotation, 237 had a label that reaches an *Ecosystem Category* and *Ecosystem Type* pair of Figure 2a (*e.g.* Human: skin), and on these Trapiche reached an F1 score of 0.58 (95% CI 0.48–0.67) (Figure 3a). The Trapiche score separated reliable from unreliable predictions. Keeping only confident predictions (score ≥ 0.01) retained 75.9% of these samples and raised the F1 score to 0.68 (0.58–0.77), an increase of 0.10 (0.05–0.16), whereas the discarded predictions had an F1 score of 0.26 (0.11–0.45). The same trend was observed against existing MGnify annotations of studies annotated below the *Ecosystem* level, restricted to the samples not used to train the taxonomy model, where the F1 score rose from 0.61 (0.56–0.66) to 0.73 (0.69–0.77), retaining 80.9% of samples (Supplementary Figure 5). The threshold was not tuned to the curated set. On the independent benchmark, it kept 93.5% of samples without changing the F1 score (0.85 with and without it), and on all three references the F1 score rose steadily with stricter thresholds, without a peak near 0.01 (Supplementary Figure 7). The benefit of text depended on the data (Supplementary Table 3). On the benchmark, it was largest for the shortest study descriptions (20 words or fewer), with F1 of 0.53 using taxonomy alone and 0.89 with text. Against MGnify annotations, text improved predictions for assemblies (0.58 to 0.73) and shotgun metagenomes (0.59 to 0.87), but not for amplicon data (0.64 and 0.58), where combining text and taxonomy helped only once low-score predictions were discarded (0.70, keeping 79.7% of samples). The F1 score of confident predictions varied across biome pairs, from 0.93 for soil (n = 23) and 0.77 for marine (n = 56) samples to 0.50 for built environment samples (n = 12) (Figure 3b). Biomes with a high per-term F1 (≥ 0.7, at least five curated samples) showed strong enrichment compared with existing annotations. Confident annotation of human skin samples increased by 43.5%, fish digestive system by 8.7%, and soil by 3.5% (Supplementary Figure 3). These gains show that combining text and taxonomy uncovers overlooked or ambiguous biomes.

Three example studies illustrate how Trapiche predictions perform on studies that contain samples from multiple biomes (Supplementary Figure 6). In PRJEB15194, which investigated microbial communities in bulk soil and rice rhizospheres, Trapiche’s predictions accurately captured the mixed soil and plant associated sampling design; the 313 samples without a confident prediction were also predicted as plant root or rhizosphere. PRJNA355323 comprises a wide range of samples from Hong Kong, including household surfaces, skin, and indoor air. In this case, Trapiche confidently predicts those samples from the built environment and human skin, consistent with the study description; the 305 low-probability predictions correspond to marginal or underrepresented classes not present in our curation dataset (e.g. air and birds). PRJEB6345, a neonatal microbiota study, highlights an example where Trapiche performs less well. In this study, 742 of the 1,049 annotated samples were predicted as microbial:bacteria, a misclassification likely due to ambiguous text metadata and the low diversity in the neonatal microbiome. All of these predictions fell below the confidence threshold. Nevertheless, Trapiche confidently predicted 304 samples, mostly from the human digestive system (n = 267) and skin (n = 24).

Together, these results show that Trapiche can predict annotations for large, heterogeneous metagenomic collections with context-aware precision, producing accurate biome labels that extend and refine public resources.

## Discussion

Trapiche is an open and scalable framework for predicting biome annotations of metagenomic datasets. By integrating textual metadata with taxonomic profiles, it delivers more accurate predictions than existing biome classifiers (EXPERT and ONN4MST) that just use one source of information for prediction. The multi-source design of Trapiche transforms inconsistently annotated microbiome samples into standardised, interoperable biome labels.

Our benchmarking analyses demonstrated that integrating textual and taxonomic information yields a tangible advantage over a single approach, because textual metadata capture experimental intent while taxonomic profiles reflect biological state (25). The improvement was especially evident for engineered and environmental samples, biomes that composition-based models often misclassify. Comm2Vec captures the structure of microbial communities. It represents taxa as continuous vectors rather than as unrelated labels, raising the maximum F1 score from 0.72 to 0.81, a 12.5% relative increase over one-hot encoding (Supplementary Figure 2). Unlike methods that embed taxonomy solely from hierarchical graphs (e.g. DeepToA (7)), Comm2Vec learns from clades that co-occur in real samples. This grounds the embeddings in observed patterns rather than just taxonomic labels. As a result, Comm2Vec encodes ecological relationships directly in the latent space, making the representations more accurate and biologically interpretable.

Trapiche also has some limitations. The GOLD ecosystem classification, although useful for interoperability, groups some important environments into broad categories. For example, key food-production hosts such as salmon, chicken and cattle are subsumed under broad groups such as “fish,” “bird,” or “mammal,” which makes it difficult for researchers to locate the specific biomes of interest. Our modified version of GOLD mitigates some of these issues, but it is not exhaustive; closer alignment with ENVO (26) could offer finer resolution. However, ENVO does not cover engineered biomes. Text predictions rely on study descriptions, and many studies provide minimal text. Against existing MGnify annotations, adding text improved assembly and shotgun predictions but not amplicon predictions unless low-score predictions were discarded (Supplementary Table 3). Taxonomy profiles can also fail for rare taxa and studies containing a wide range of biomes. This was reflected in the re-annotation of MGnify studies annotated only at the ecosystem level, which combine samples from several biomes under one description. In these studies, the F1 score, computed per sample as in Figure 3a, was 0.58 (0.68 for confident predictions), compared with 0.85 (95% CI 0.78–0.90) for the same metric on the benchmark. Finally, biomes that are rarely sampled and/or underrepresented in the training set are more prone to erroneous or poorly supported predictions, as well as low biomass samples where the data do not give sufficient ecological signal. The Trapiche score flags many of these cases. In the re-annotated MGnify studies, a threshold of 0.01 set aside 20.9% of predictions and raised the F1 score on curated samples from 0.58 to 0.68. We therefore recommend filtering predictions by score, at the cost of leaving some samples without a refined label. Trapiche is also slower than composition-only tools such as EXPERT, because it runs a language model in addition to its taxonomy model. As more datasets are incorporated into resources such as MGnify, we expect more edge cases, such as contaminated samples, experimental or technical control samples, and the increasing use of defined microbial consortia (27) that will need improved quality checks and clearer uncertainty estimates. Several directions could address these limitations. Advances in language models should improve the text component, both through further domain adaptation and through larger models as they become cheaper to run. Publications linked to sequencing records could supplement studies with minimal descriptions, as the papers often contain more detailed information on sampling sites and experimental design. Finally, periodic model retraining as public repositories grow will improve coverage of rare and underrepresented biomes. Together, these improvements will help Trapiche reach finer detail and broader use.

Trapiche’s implementation makes it directly interoperable with major metagenomic resources. It classifies each sample into a single biome in the GOLD ecosystem ontology, ensuring that its outputs align with resources like MGnify (4), GOLD (24), and domain-specific databases such as the BGC Atlas (28). For taxonomy, Trapiche works on MGnify-formatted SILVA and GTDB outputs, covering both amplicon and shotgun datasets.

Trapiche provides a multi-source framework for contextualised biome prediction. It combines textual metadata and taxonomic composition within a single system. This integration improves prediction, outperforming composition-only biome classifiers. By aligning context and composition, Trapiche captures experimental design information that microbial profiles alone cannot. It refines and deepens biome annotations across thousands of metagenomic studies. Together, these advances transform biome annotation from description to interpretation, increasing the value of public metagenomic resources.

## Materials and Methods

### Training and validation datasets

Taxonomic profiles were sourced from MGnify for sequence datasets analysed with pipeline versions 4 or above. This data, retrieved via the MGnify API in June 2023, included taxonomic profiles derived from ‘Taxonomic analysis SSU rRNA’, ‘Taxonomic analysis LSU rRNA’, and the proteins best hits against Uniref90 (known as ‘Diamond annotation’). Analyses lacking at least one genus-level annotation were excluded. Private studies and samples annotated only with generic lineages (e.g. root:Host-associated, root:Mixed) were excluded. The resulting training dataset comprised 243,373 samples from 2,740 studies, spanning a diverse range of biomes.

### Test dataset

An independent test dataset was compiled from metagenomic studies not included in MGnify as of June 10th, 2023. This dataset was obtained by using the ENA API to select for all metagenome studies (NCBI taxonomy ID 408169) with an amplicon library strategy and excluding those present in MGnify. This list was further filtered for biomes defined in the GOLD ontology. The study description deposited in ENA was manually reviewed to verify the biome annotation, aiming for five studies per biome category. The final test dataset comprised 9,382 sequencing runs (8,927 samples) from 94 studies, covering 21 ENA biome lineages with one to eight studies each, including marine, wastewater, food production, human gut, skin and rhizosphere.

For the benchmarking analyses (Figure 2), a subset of this test dataset was used. Of the 8,927 test samples, 6,050 from 93 studies had MGnify v5 taxonomic profiles, the input required by all taxonomy-based methods. The benchmark retained samples for which every evaluated method (EXPERT, ONN4MST at each of its reported thresholds, the text-based model, and Trapiche with and without text) returned a non-null top prediction. These formed the CAFA evaluation set (5,244 samples from 91 studies). For the pair-based metric, samples whose amended-ontology ground truth did not resolve to a complete Ecosystem Category:Ecosystem Type pair were also excluded, giving 4,459 samples from 87 studies. Ground-truth annotations were taken from the biome annotation field of the ENA metadata and normalised against the amended ontology, without further per-sample manual re-curation.

### Biome categories utilised for classification

A derivative of the GOLD ontology covering both environmental and engineered ecosystems (also used within MGnify) was used for biome assignment. The minor modifications to the ontology were aimed at optimising the structure. For example, the ‘*Host Associated*’ branch of the ontology was restructured to reflect the correct taxonomic relationships among the hosts which included the uniform introduction of a node labelled ‘animal’ thereby circumventing ‘Mammals’ and ‘Animals’ appearing as sibling nodes. The details of all of the modifications are specified in the Trapiche repository (see Data Availability).

### Comm2Vec: Microbial communities embeddings

First, a single taxonomic tree was constructed to facilitate biome annotation across multiple reference taxonomies. The base of this tree was formed using the Genome Taxonomy Database (GTDB, release 214) (13). To accommodate differences between GTDB and SILVA (14), the taxonomic tree was enriched using the SSU and LSU taxonomy annotations of MGnify amplicon datasets (SILVA release 128 for MGnify pipeline v4.0 and SILVA release 132 for pipelines v4.1 and v5.0). The term “Candidatus” was removed from the taxonomic lineages for better alignment of the different SILVA releases. Additionally, metadata files from GTDB were utilised to map corresponding taxonomic names (from National Center for Biotechnology Information, NCBI (15)) to SILVA names, again removing “Candidatus” for consistency. GTDB’s dictionaries to NCBI taxonomy were employed to add corresponding edges. This process resulted in a cyclic graph comprising 171,007 nodes, representing clades from the utilised taxonomies and converging where possible.

To derive embeddings for microbial communities, a model was trained to reduce the dimensionality of taxonomic annotations and integrate different reference taxonomies into a single space. For each sample, the subgraph of the taxonomic tree was calculated. Nodes within this subgraph were randomly shuffled to generate sequences, which served as a corpus of 264,766 sequences for training embeddings using the skip-gram Word2Vec algorithm (Gensim v4.3.2 (16)). The model produced vectors of size 200, using a window size of 50, and only included nodes present in at least 160 samples. Microbial community embeddings were modelled by averaging the node embeddings of all genera present in a sample, regardless of the reference taxonomy.

### Biome classification using taxonomic profiles

A classifier was trained to predict each sample’s biome from its taxonomic profile, using the curated study biome annotations as training labels.

To address uncertainties in the inherited biome annotations, a fuzzy biome annotation approach was adopted. A matrix was created where each row represented a sample, and each column a node of the amended GOLD biome ontology. The value in each column was set to 1 if the sample contained an annotation for that node. The k = 10 nearest neighbours (excluding those from the same study) were calculated for each sample, and the matrix was populated based on the frequency of node annotation in these neighbours. This matrix served as the target for training.

A feed-forward neural network (FFN) was trained, comprising three intermediate layers with ReLU activation (57,600, 28,800 and 28,800 units, respectively), each followed by a dropout rate of 0.5, and a softmax output layer over 89 biome classes. Training used the Adam optimiser, a batch size of 1,024 and a categorical focal loss (gamma = 0.5, alpha = 0.25). Within each biome class, 20% of studies were held out for testing and 30% of the remaining studies for validation, so that no study contributed samples to more than one set. Rare classes were augmented with synthetic Comm2Vec embeddings. For each rare biome, the distribution of every Comm2Vec dimension across that biome’s training samples was computed, and synthetic embeddings were made by sampling each dimension at random from its distribution. Abundant classes were capped at the 75^th^ percentile of class size. Network width and the focal-loss parameters were chosen by the area under the precision–recall curve on the validation studies, averaged over four random study-level splits, with early stopping after 30 epochs without improvement and the learning rate reduced tenfold after 15. After evaluation, the final model was refitted on all studies with the selected settings and trained for 90 epochs.

Following this, a refinement stage was initiated, employing a K-nearest neighbors (KNN) classification (k=10) focused exclusively on samples with the consensus annotation. The Comm2Vec model and the taxonomy-based classifier are available at https://huggingface.co/microbiome-informatics/trapiche-biome-vectorizer-taxonomy and https://huggingface.co/microbiome-informatics/trapiche-biome-classifier-taxonomy.

### Domain-adapted language model

To adapt PubMedBERT (now named BiomedBERT; microsoft/BiomedNLP-BiomedBERT-base-uncased-abstract-fulltext) to the language of metagenomics study descriptions, we continued its training with masked language modelling (MLM) on an unlabelled corpus of 4,896 study descriptions (titles and abstracts) from MGnify. Input text was tokenised with a maximum sequence length of 256 tokens, and 15% of input tokens were randomly masked. Training used a batch size of 8, a learning rate of 5e-5 and 3 epochs. The resulting model is available at https://huggingface.co/microbiome-informatics/BiomedBERT_mgnify_studies.

### Biome multi-label classifier

#### Training Data

The classifier was fine-tuned on synthetic study descriptions. A large language model (ChatGPT o1 (17)) was prompted with randomly sampled lineages for each biome class to produce realistic metagenomic study titles and abstracts, using diverse terminology and ecological contexts. Each synthetic record was labelled with the biome lineage(s) it was generated for. The resulting set comprised 5,165 descriptions, of which 4,320 covered the 53 GOLD biome classes and 845 were non-informative. Real study descriptions were used for language-model adaptation (see above) and for evaluation (see Evaluation).

#### Training Procedure

A multi-label classification model was trained to predict the biome of origin for metagenomic samples by fine-tuning a BERT-based architecture. Each description was assigned one or more labels drawn from a set of 53 biome classes defined by the GOLD environmental classification ontology. All samples were encoded into token IDs (maximum sequence length set to 256 tokens), attention masks, and segment embeddings as required by the BERT model. Fine-tuning was conducted with the Trainer API in the Hugging Face Transformers library, and the model head was configured for multi-label classification using a sigmoid output layer and binary cross-entropy with logits (BCEWithLogitsLoss).

Training was executed for 45 epochs with an initial learning rate of 5×10^-5^ and a batch size of 8, and optimisation was carried out using the AdamW algorithm. Early stopping was enabled, and patience was set to 12 epochs of no improvement in macro F2 score on the validation set. The released model is the checkpoint from the first fold of the five-fold cross-validation described under Evaluation. It is available at https://huggingface.co/microbiome-informatics/trapiche-biome-classifier-text.

#### Evaluation

Three text encoders were compared for the multi-label GOLD ecosystem classification task, using study titles and abstracts as input. These were a general-domain model (bert-base-cased), a life-science model (PubMedBERT, microsoft/BiomedNLP-PubMedBERT-base-uncased-abstract-fulltext), and the same PubMedBERT model after in-domain masked language-model adaptation on MGnify study descriptions. All models were fine-tuned with a multi-label classification head (sigmoid activation with binary cross-entropy) over the 53 GOLD labels plus a non-informative class, with a maximum sequence length of 256 tokens, a batch size of 8, a learning rate of 5×10^-5^, 45 epochs, and a fixed random seed, under a five-fold cross-validation scheme. Per-class decision thresholds were grid-searched over 101 evenly spaced values on the validation-fold outputs and averaged across folds. Each fold was evaluated on held-out single-biome and multiple-biome sets. The single-biome set comprised 115 real ENA study descriptions (from studies not in MGnify at the time) (title and abstract) from studies created between April 2021 and March 2023, each labelled with one of 16 GOLD labels taken from the study’s sample annotations. The multiple-biome set comprised 74 synthetic descriptions, each generated with a large language model (ChatGPT o1) from a pair of single-biome studies with different GOLD lineages (144 label assignments in total). Performance was reported as macro-averaged precision, recall, F1, and F2 scores, together with per-class classification reports.

### Hybrid approach for biome prediction

To integrate text-based and taxonomic-based biome information we developed a method that utilises textual information at the study level to narrow down potential biomes using the text-based classification approach, followed by a subsequent refinement of the biome prediction on a sample by sample basis. This refinement step employs a constrained classification using taxonomy-based classification from the MGnify analysis results. In this phase, only biomes identified within the “potential annotation space” are considered as target categories. This step ensured that the biome predictions were aligned with the contextual information gathered from the study-level text analysis. This dual-based approach facilitated a more nuanced and accurate prediction of biomes.

The Trapiche score reported for each prediction is the probability attached to the selected lineage. The text branch is a multi-label head trained with sigmoid activation and binary cross-entropy, from which per-label probabilities are obtained as the sigmoid of the logits, and labels are selected using the averaged per-class thresholds. The taxonomy branch is a multi-layer perceptron over Comm2Vec embeddings with a softmax output that produces per-tag probabilities decoded to a top lineage. When both branches contribute, the text predictions define a candidate space that masks non-matching taxonomy tags before the taxonomy top prediction is re-selected, and the score reported for the selected lineage is the harmonic mean of the constrained taxonomy score and the matching text score (halved in the special case where the two scores are numerically equal). Predictions with a score of at least 0.01 were considered confident (Figure 3).

### Baseline prediction method

For benchmark comparison purposes, a baseline method using a k-nearest neighbours (KNN) algorithm on one-hot-encoded taxonomic profiles was developed (Baseline_knn; Supplementary Figure 2). The KNN model was configured with k=30 to ensure a robust comparative framework. To enhance the diversity of the voting pool and avoid over-representation of any single study, the number of votes per study was capped at 10. This restriction guaranteed that the final vote for a sample was influenced by at least three different studies, thereby increasing the reliability of the baseline predictions.

The Jaccard distance metric was utilised, measuring the similarity based on the set of genera present in each sample. The fuzzy target matrix, previously mentioned, was employed in this process. The voting mechanism was designed such that the common lineage of all voted nodes, each having a minimum fraction of 0.5, determined the final vote for a sample’s biome classification.

This baseline method provided a standard against which the performance of the mixed approach for biome prediction could be evaluated, ensuring a comprehensive and fair benchmarking process.

### Benchmarking of biome classification tools

We searched the literature for tools that predict the biome of a metagenomic sample within the GOLD ecosystem classification or the MGnify biome ontology derived from it. Comparator tools had to (i) predict labels in this ontology, (ii) provide a released, pre-trained model that can be applied to new samples without retraining, and (iii) run on MGnify taxonomic profiles. EXPERT v0.2 (8), which provides a general model of MGnify biomes and supports transfer learning, and its predecessor ONN4MST v0.2 (6) met all three criteria. EXPERT, the more recent of the two, was used as the main comparator. DeepToA (7) predicts ten broad “theaters of activity” rather than GOLD ecosystem categories, requires functional as well as taxonomic profiles, and is distributed only as a web service, which has not responded to access attempts since at least December 2025 (last attempt 8 December 2026). MGM (9) and similar foundation models can be fine-tuned to predict MGnify biome lineages, but MGM is released as a pretrained base model to be fine-tuned with labelled samples, without a ready-to-use biome classifier, so benchmarking it would mean training a new model. Source-tracking methods such as SourceTracker (18) and FEAST (19) estimate the contributions of user-supplied source communities rather than assigning biomes from a fixed ontology, and were not considered.

The predictive performance of the developed tool was benchmarked against other existing tools. While acknowledging differences in scope, methodologies used, and overall objectives, this comparison aimed to illustrate the relative performance of Trapiche. The tools included in the benchmark were EXPERT v0.2 (8) and ONN4MST v0.2 (6). Trapiche predictions for the benchmark were generated with Trapiche v1.1.5, using its built-in text classifier. Additionally, the feed-forward neural network (FFN), the text-based model, and the Trapiche mixed approach were compared. For the text-only configuration, the highest-probability label of Trapiche’s text classifier (after the sample-over-study heuristic, from the same v1.1.5 run) was taken as the prediction, with its probability as the score; every benchmark sample had one, so the evaluation sets were unchanged. The MGnify pipeline (version 5) was run on these studies for taxonomic annotation, generating files compatible for ingestion by each of the compared methods. For the comparison, three metrics were employed, namely precision, recall and F1 score. These metrics were calculated for nodes at a minimum of three levels in the GOLD ontology. For each node, precision and recall of each method were calculated, along with the average value of these metrics across nodes.

EXPERT v0.2 was installed from its CPU release (Python 3.8, TensorFlow-CPU 2.3.1, package versions pinned as in its environment file) and run with its general model on the 6,050 test samples with MGnify v5 SSU taxonomy, the same files given to ONN4MST. Per-sample OTU tables (runs pooled per sample) were combined into a count matrix and converted with expert convert, using an NCBI Taxonomy database built from the archived taxdump of 1 November 2020; current NCBI Taxonomy releases rename the superkingdom rank, which prevents EXPERT from mapping any taxon. Predictions were made with expert search in CPU mode. For both EXPERT and ONN4MST, the top lineage was taken along the most probable path and truncated at the deepest layer whose probability reached the threshold; of the two thresholds evaluated (0.1 and 0.5), the one with the higher CAFA Fmax was used, which for EXPERT was 0.5. All 131 EXPERT biome labels mapped to the amended ontology.

Precision–recall performance across the full ecosystem ontology was evaluated using the CAFA-Evaluator library (cafaeval (20)). Predicted and ground-truth term sets were parsed from tab-separated OBO-style files, projected onto per-namespace matrices, and propagated up the ontology directed acyclic graph, following is_a and part_of relations, using a topological-sort-based maximum rule so that each node inherited the maximum score of its subgraph. Score thresholds from 0.01 to 0.99 in steps of 0.01 were evaluated; at each threshold, per-sample precision and recall were computed under CAFA normalisation, with precision normalised by the number of predicted terms and recall by the number of ground-truth terms, and were then macro-averaged across samples to yield one precision–recall curve per method. F1 iso-lines from 0.1 to 0.9 were overlaid on a 500×500 grid.

The complementary pair-based metric (Figure 2b) collapsed each sample’s finest predicted lineage to an Ecosystem Category:Ecosystem Type pair. A prediction was counted as an exact match when its lineage tokens contained the ground-truth pair, as ‘Partial’ when the predicted and ground-truth lineages shared at least one token but not the complete pair, and as ‘Other’ otherwise. Per-node precision and recall were then macro-averaged. F1 was computed as the harmonic mean of the macro-averaged precision and recall. Where a predicted lineage matched more than one pair, one was chosen arbitrarily; all results were computed with a fixed Python hash seed (PYTHONHASHSEED=0).

Samples from the same study are not independent, so confidence intervals were estimated with a study-level (cluster) bootstrap. In each of 1,000 replicates, studies were resampled with replacement and every sample of a drawn study was included each time it was drawn. All metrics were recomputed exactly as for the full data, with the same replicates for every method so that comparisons were paired. We report 95% percentile intervals and, for differences between methods, two-sided bootstrap p-values (twice the smaller fraction of replicates on either side of zero). A sample-level bootstrap gave intervals 3–11 times narrower and was not used.

### Computational resource benchmarking

To compare computational efficiency (Supplementary Table 1), Trapiche, EXPERT and ONN4MST were run on the same 6,050-sample subset of the unseen evaluation dataset, on the EMBL-EBI Codon SLURM cluster using CPU-only nodes. Trapiche v1.1.5 was installed via its CPU distribution (pip install .[cpu], with dependencies pinned to the versions in the release lock file), and ONN4MST was run in CPU mode (–g 0 –s 0). Trapiche and EXPERT ran on nodes of the same type (AMD EPYC 9555); ONN4MST ran on other nodes of the cluster. Each tool was submitted as SLURM batch jobs, and wall time, reserved memory, and peak resident memory were captured. Trapiche processed all 6,050 samples in a single job, whereas ONN4MST required the input to be split into 13 shards of up to 500 samples. Each shard needed a separate preprocessing job and prediction job (26 jobs), plus one input-check job, for 27 jobs in total. EXPERT ran as three single-core jobs (building the count matrix, expert convert and expert search) and needed no sharding. The number of jobs, total wall time, peak and reserved memory per job, and the memory×wall-time product were aggregated for each tool. To measure how Trapiche scales, it was also run on nested random subsets of 1, 500, 1,000, 2,000, 3,000, 4,000, 5,000 and 6,050 of these samples (one single-core job each, on the same node type and with the same settings), and a straight line was fitted to wall time against the number of samples.

### Reannotation of MGnify studies

Trapiche v1.1.3 was run on all public MGnify (study, sample) pairs with taxonomic profile files (SSU, LSU and Diamond annotations) as of September 2026. This comprised 372,124 pairs covering 363,966 samples from 3,463 studies, processed in chunks of 2,000 pairs. Trapiche v1.1.3 differs from v1.1.5, the archived release, only in the location from which the models are downloaded; the model files are the same. Rerunning v1.1.5 on 86,000 of these pairs (43 of the 187 input chunks, including every chunk with a manually curated sample) gave the same predicted lineages for every pair and the same confident calls (score ≥ 0.01), with score differences below 10^-4^. Studies annotated only to the ecosystem level were those with a biome-hierarchy depth below three, comprising 22,603 (study, sample) pairs from 69 studies. Of these, 21,990 received a final prediction. For analysis, predicted lineages were trimmed to four levels, normalised, and host_associated:invertebrates:cnidaria was remapped to host_associated:cnidaria.

To validate the re-annotations, up to five samples per study were drawn from the coarse biome classification set and manually curated (417 records for 414 unique samples across 93 studies). Each curated record was assigned a GOLD-format classification, an integer confidence score (1–3), one or more evidence sources (typically ENA biosample metadata, MGnify sample metadata, and the associated publication), and free-text evidence and notes. Samples were drawn at random from MGnify studies annotated only at the ecosystem level and curated manually. Curated labels were normalised and trimmed to four GOLD levels. Only annotations at least three levels deep were kept. This yielded 281 confident curations across 63 studies. Predictions were compared with the curated labels for the 267 of these samples (60 studies) present in the v1.1.3 run. Curated labels were mapped from the GOLD classification to the amended ontology, and curated labels and predictions were collapsed to the *Ecosystem Category* and *Ecosystem Type* pairs used in Figure 2a, counting animal digestive systems with no host group as non-human digestive systems; the 237 samples whose curated label reached a full pair were evaluated. For each sample, precision was the fraction of predicted pair terms that matched the curated pair and recall the fraction of curated pair terms that were predicted, with the *Ecosystem Type* counted only when the *Ecosystem Category* matched; a prediction that stopped above the pair level was scored on its *Ecosystem Category* alone, and a prediction with neither was given a precision of zero. Precision and recall were averaged over the samples that kept a prediction, and the F1 score was calculated as their harmonic mean (Figure 3a). This was computed for all predictions and for those above increasing score thresholds, and 95% confidence intervals were estimated with the study-level bootstrap described above (1,000 replicates). The same analysis was repeated using as reference the existing annotations of MGnify studies whose biome reaches a pair, excluding the samples in the training set of the taxonomy model (71% of them), which leaves 86,112 samples from 970 studies (Supplementary Figure 5), and on the 4,459 samples of the benchmark pair evaluation, with the Trapiche v1.1.5 predictions and scores and the benchmark ground truth (Supplementary Figure 7). For each pair, an F1 score was calculated from the precision averaged over the curated confident predictions in that pair and the recall averaged over the curated confident samples labelled with it (Figure 3b). Because most pairs had few curated studies (one to 19), its 95% confidence intervals were estimated from 1,000 bootstrap replicates of curated samples rather than studies. Per-term F1 (Supplementary Figure 3) was computed by hierarchical prefix membership. For each prefix of the predicted lineage, a true positive was recorded when that prefix occurred in the ground-truth lineage and a false positive otherwise, with the symmetric procedure applied to the ground-truth prefixes, and F1 calculated per term as the harmonic mean of the resulting precision and recall. Predictions below the confidence threshold were treated as missing.

Biome enrichment (Supplementary Figure 3) was computed relative to a baseline of the 432,861 public MGnify (study, sample) pairs already annotated below the ecosystem level (biome-hierarchy depth greater than two), with lineages trimmed to four levels and normalised identically to the coarse biome classification set. For each term, the percentage change was calculated as (new − existing) / existing × 100, where ‘existing’ is the baseline count and ‘new’ is the count added by confident re-annotations (score ≥ 0.01). Only terms whose per-term hierarchical F1 (from the 267 curated samples) was at least 0.7, with at least five curated samples, were retained; this threshold is therefore a per-term F1 cutoff on the ontology tree, applied in addition to the per-sample score cutoff. The reported terms are those with a positive percentage increase among terms with more than 100 samples after re-annotation.

### Implementation and availability

Trapiche is implemented in Python (versions 3.11 and 3.12) and released under the Apache-2.0 licence. It runs on Linux and macOS, on CPU or CUDA GPU, and is installed with pip (pip install .[cpu] or .[gpu]). The text classifier uses PyTorch and Hugging Face Transformers, and the taxonomy classifier uses TensorFlow/Keras. On first use, Trapiche downloads its three models (the text classifier, the Comm2Vec vectoriser and the taxonomy classifier) from the Hugging Face Hub; for offline use, each can be read from a local directory. A run needs about 34 GiB of memory, independent of the number of samples (Supplementary Table 1). Trapiche is run from the command line (trapiche input.ndjson) or from Python (TrapicheWorkflowFromSequence), and the text, vectorisation and taxonomy steps can each be switched off.

#### Input

Trapiche reads newline-delimited JSON (NDJSON), one object per sample, with the following keys, all optional: project_id and sample_id, which identify the study and the sample; project_description_text, the study title and abstract as free text (or project_description_file_path, a path to a text file containing them); sample_description_text, a description of the sample; and sample_taxonomy_paths, a list of the sample’s taxonomic profiles. With the option ––sample-study-text-heuristic, the text classifier is applied to both the study and the sample descriptions and the union of the predicted labels is kept. Taxonomic profiles are MGnify taxonomy tables, either tab-separated tables with a semicolon-separated lineage column, as produced for SSU and LSU rRNA (SILVA), or tables of DIAMOND best hits against UniRef90, recognised by “diamond” in the file name. Both may be gzip-compressed. Only the presence of taxa is used, not their abundance. A study-level taxonomy table can be given instead of per-sample files (taxonomy_study_tsv).

#### Output

Trapiche writes NDJSON, one object per sample, adding to the input keys: text_predictions, the biome lineages predicted from the text; raw_unambiguous_prediction, the taxonomy-only prediction; constrained_unambiguous_prediction, the taxonomy prediction restricted to the text predictions; final_selected_prediction, the selected lineage in the amended GOLD ontology with its Trapiche score; and final_selected_prediction_GOLD, the same lineage in the original GOLD ontology. Lineages are colon-separated paths from the root (for example, root:Environmental:Aquatic:Marine). From the Python API, Trapiche also returns a per-study summary that groups samples by predicted biome. Logs record the parameters and model versions used.

#### Test data

The repository includes example taxonomy files (SSU and LSU rRNA tables from one MGnify run) and integration tests of the command-line and Python interfaces (python –m unittest discover –s test).

#### EDAM annotation

Topics: Metagenomics (topic_3174), Microbial ecology (topic_3697), Machine learning (topic_3474), Natural language processing (topic_0218). Operation: Classification (operation_2990). Formats: JSON (format_3464) for input and output, and TSV (format_3475) for taxonomic profiles.

#### Availability

Project name: Trapiche. Project home page: https://github.com/Finn-Lab/trapiche. Archived version: https://doi.org/10.5281/zenodo.24934493 (v1.1.5). Operating systems: Linux, macOS. Programming language: Python. Other requirements: Python 3.11 or 3.12, PyTorch, TensorFlow, Hugging Face Transformers; about 34 GiB of memory. Licence: Apache-2.0.

### Ethics

This study used only publicly available sequence data and metadata from ENA and MGnify. No new samples were collected, and no ethics approval was required.

## Data Availability

Trapiche is open source and available at https://github.com/Finn-Lab/trapiche under the Apache-2.0 licence. The release accompanying this manuscript (v1.1.5) is archived at Zenodo (https://doi.org/10.5281/zenodo.24934493 (29); all versions: https://doi.org/10.5281/zenodo.24934492). Trapiche retrieves its models from the Hugging Face Hub (https://huggingface.co/microbiome-informatics), where the versions used in this work are archived with DOIs. These are the text-based biome classifier (trapiche-biome-classifier-text, https://doi.org/10.57967/hf/12439), the Comm2Vec taxonomic vectoriser (trapiche-biome-vectorizer-taxonomy, https://doi.org/10.57967/hf/12440) and the taxonomy-based biome classifier (trapiche-biome-classifier-taxonomy, https://doi.org/10.57967/hf/12441). The domain-adapted language model is available as BiomedBERT_mgnify_studies (https://doi.org/10.57967/hf/12442; BiomedBERT was formerly named PubMedBERT). The amended GOLD ecosystem ontology and its modifications are distributed with the Trapiche repository and the vectoriser model. Taxonomic profiles used for training were retrieved from MGnify (https://www.ebi.ac.uk/metagenomics) via the MGnify API, and the test datasets from the European Nucleotide Archive (https://www.ebi.ac.uk/ena). The training and test datasets for the taxonomy and text models (including the synthetic text training set), the manually curated annotations (281 samples from 63 studies, and the full curation set), and the Trapiche v1.1.3 re-annotations of MGnify (all 372,124 public study-sample pairs, and the 21,990 samples from studies annotated only at the ecosystem level), the benchmark samples’ taxonomic profiles, and the benchmark predictions of Trapiche, EXPERT and ONN4MST with their bootstrap confidence intervals and compute measurements are available at Zenodo (https://doi.org/10.5281/zenodo.24938621). The code and intermediate data used to produce the figures and tables are available at https://github.com/Finn-Lab/trapiche-manuscript-analyses and archived at Zenodo (https://doi.org/10.5281/zenodo.25190066). ONN4MST v0.2 was obtained from https://github.com/HUST-NingKang-Lab/ONN4MST (release v0.2). EXPERT v0.2 and its general model were obtained from https://github.com/HUST-NingKang-Lab/EXPERT (releases v0.2 and v0.2-m).

## Supplementary Data

Supplementary Figures 1 to 7 and Supplementary Tables 1 to 3 are provided in the Supplementary Data file. The source data for all figures and tables are available at Zenodo, as described under Data Availability.

## Author Contributions

Santiago Sanchez: Conceptualisation, Methodology, Software, Formal analysis, Investigation, Data curation, Visualisation, Writing – original draft, Writing – review & editing. Alexandra Camicia: Data curation, Validation, Writing – review & editing. Martin Beracochea: Software, Writing – review & editing. Lorna J. Richardson: Formal analysis, Validation, Writing – review & editing. Robert D. Finn: Conceptualisation, Methodology, Supervision, Project administration, Funding acquisition, Writing – review & editing.

## Acknowledgements

ChatGPT o1 (OpenAI) was used to generate the synthetic study descriptions used to train and evaluate the text classifier (see Methods). During the preparation of this work, the authors used Claude (Anthropic) to improve the language and readability of the manuscript and to assist with writing and debugging analysis code. All AI-assisted text and code were reviewed, edited and validated by the authors, who take full responsibility for the content of the publication.

## Funding

This project has received funding from the European Union’s Horizon 2020 research and innovation programme under grant agreement No 952914 (FindingPheno).

## Conflict of Interest

None declared.

## Notes

https://doi.org/10.5281/zenodo.24938621

https://doi.org/10.5281/zenodo.24934492

https://github.com/Finn-Lab/trapiche

https://doi.org/10.57967/hf/12439

https://doi.org/10.57967/hf/12440

https://doi.org/10.57967/hf/12441

https://doi.org/10.57967/hf/12442

### Competing Interest Statement

The authors have declared no competing interest.

## References

1. Qian J, Wu Z, Ma L et al. Metagenomic insights into correlation of microbiota and antibiotic resistance genes in the worker-pig-soil interface: A One Health surveillance on Chongming Island, China. J. Hazard. Mater. Adv. 2025; 18: 100648. 10.1016/j.hazadv.2025.100648

2. Berg G, Rybakova D, Fischer D et al. Microbiome definition re-visited: old concepts and new challenges. Microbiome 2020; 8: 103. 10.1186/s40168-020-00875-0

3. Gonçalves RS and Musen MA. The variable quality of metadata about biological samples used in biomedical experiments. Sci. Data 2019; 6: 190021. 10.1038/sdata.2019.21

4. Richardson L, Allen B, Baldi G et al. MGnify: the microbiome sequence data analysis resource in 2023. Nucleic Acids Res. 2023; 51: D753–D759. 10.1093/nar/gkac1080

5. Chen I-MA, Chu K, Palaniappan K et al. The IMG/M data management and analysis system v.7: content updates and new features. Nucleic Acids Res. 2023; 51: D723–D732. 10.1093/nar/gkac976

6. Zha Y, Chong H, Qiu H et al. Ontology-aware deep learning enables ultrafast and interpretable source tracking among sub-million microbial community samples from hundreds of niches. Genome Med. 2022; 14: 43. 10.1186/s13073-022-01047-5

7. Zeng W, Gautam A and Huson DH. DeepToA: an ensemble deep-learning approach to predicting the theater of activity of a microbiome. Bioinformatics 2022; 38: 4670–4676. 10.1093/bioinformatics/btac584

8. Chong H, Zha Y, Yu Q et al. EXPERT: transfer learning-enabled context-aware microbial community classification. Brief. Bioinform. 2022; 23: bbac396. 10.1093/bib/bbac396

9. Zhang H, Zhang Y, Kang Z et al. MGM as a Large-Scale Pretrained Foundation Model for Microbiome Analyses in Diverse Contexts. Adv. Sci. 2026; 13: e13333. 10.1002/advs.202513333

10. Meadow JF, Altrichter AE and Green JL. Mobile phones carry the personal microbiome of their owners. PeerJ 2014; 2: e447. 10.7717/peerj.447

11. Nassar M, Rogers AB, Talo F et al. A machine learning framework for discovery and enrichment of metagenomics metadata from open access publications. GigaScience 2022; 11: giac077. 10.1093/gigascience/giac077

12. Gaio D, Tackmann J, Perez-Molphe-Montoya E et al. Enhanced semantic classification of microbiome sample origins using large language models (LLMs). GigaScience 2026; 15: giag015. 10.1093/gigascience/giag015

13. Parks DH, Chuvochina M, Rinke C et al. GTDB: an ongoing census of bacterial and archaeal diversity through a phylogenetically consistent, rank normalized and complete genome-based taxonomy. Nucleic Acids Res. 2022; 50: D785–D794. 10.1093/nar/gkab776

14. Quast C, Pruesse E, Yilmaz P et al. The SILVA ribosomal RNA gene database project: improved data processing and web-based tools. Nucleic Acids Res. 2013; 41: D590–D596. 10.1093/nar/gks1219

15. Schoch CL, Ciufo S, Domrachev M et al. NCBI Taxonomy: a comprehensive update on curation, resources and tools. Database (Oxford) 2020; 2020: baaa062. 10.1093/database/baaa062

16. Řehůřek R and Sojka P. Software Framework for Topic Modelling with Large Corpora. In: Proceedings of the LREC 2010 Workshop on New Challenges for NLP Frameworks. Valletta, Malta: ELRA, 2010, 45–50. 10.13140/2.1.2393.1847

17. OpenAI, Jaech A, Kalai A et al. OpenAI o1 System Card. arXiv doi: 10.48550/arXiv.2412.16720, 21 December 2024, pre-print: not peer-reviewed.

18. Knights D, Kuczynski J, Charlson ES et al. Bayesian community-wide culture-independent microbial source tracking. Nat. Methods 2011; 8: 761–763. 10.1038/nmeth.1650

19. Shenhav L, Thompson M, Joseph TA et al. FEAST: fast expectation-maximization for microbial source tracking. Nat. Methods 2019; 16: 627–632. 10.1038/s41592-019-0431-x

20. Piovesan D, Zago D, Joshi P et al. CAFA-evaluator: a Python tool for benchmarking ontological classification methods. Bioinform. Adv. 2024; 4: vbae043. 10.1093/bioadv/vbae043

21. Gonzalez-Porta M, Arita M, Cochrane G et al. The International Nucleotide Sequence Database Collaboration (INSDC): sustaining open sequence data at global scale. Nucleic Acids Res. 2026; advance online publication. 10.1093/nar/gkag1234

22. Devlin J, Chang M-W, Lee K, et al. BERT: Pre-training of Deep Bidirectional Transformers for Language Understanding. In: Proceedings of the 2019 Conference of the North American Chapter of the Association for Computational Linguistics: Human Language Technologies, Volume 1 (Long and Short Papers). Minneapolis, MN: Association for Computational Linguistics, 2019, 4171–4186. 10.18653/v1/N19-1423

23. Gu Y, Tinn R, Cheng H et al. Domain-Specific Language Model Pretraining for Biomedical Natural Language Processing. ACM Trans. Comput. Healthc. 2022; 3: 1–23. 10.1145/3458754

24. Mukherjee S, Stamatis D, Li CT et al. Twenty-five years of Genomes OnLine Database (GOLD): data updates and new features in v.9. Nucleic Acids Res. 2023; 51: D957–D963. 10.1093/nar/gkac974

25. Castanedo F. A Review of Data Fusion Techniques. Sci. World J. 2013; 2013: 704504. 10.1155/2013/704504

26. Buttigieg PL, Pafilis E, Lewis SE et al. The environment ontology in 2016: bridging domains with increased scope, semantic density, and interoperation. J. Biomed. Semant. 2016; 7: 57. 10.1186/s13326-016-0097-6

27. Koch H, Clavel T, Mayr C et al. From “synthetic” to defined microbial communities for clearer terminology. Nat. Commun. 2026; 17: 5283. 10.1038/s41467-026-74251-1

28. Bağcı C, Nuhamunada M, Goyat H et al. BGC Atlas: a web resource for exploring the global chemical diversity encoded in bacterial genomes. Nucleic Acids Res. 2025; 53: D618–D624. 10.1093/nar/gkae953

29. Sanchez S, Camicia A, Beracochea M et al. Trapiche: Biome classification of metagenomic datasets using text and taxonomic profiles (v1.1.5). Zenodo 2026. 10.5281/zenodo.24934493

