## Supplementary Data for "Trapiche: Biome classification of metagenomic datasets using text and taxonomic profiles"


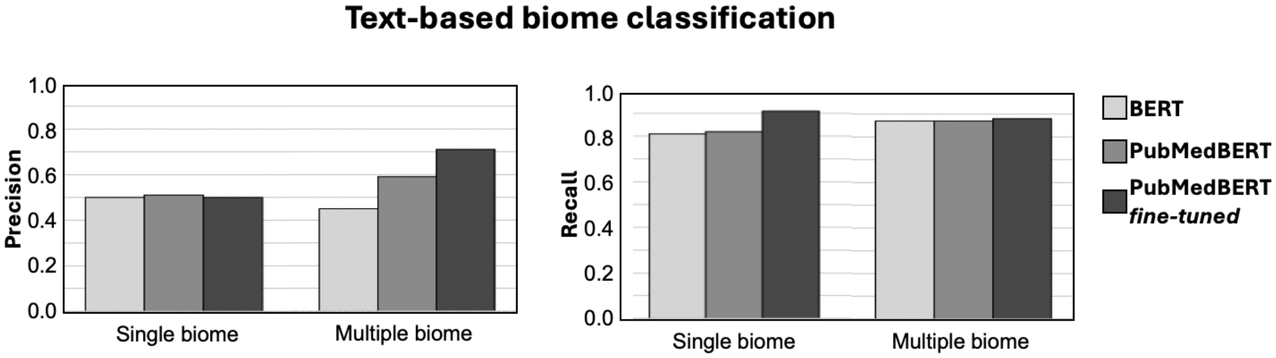


**Supplementary Figure 1.** Precision–recall performance of adapted language models for the biome classification. Progressive fine-tuning improves model performance, with general-domain models underperforming compared with life-science–specific and metagenomic fine-tuned versions. The single-biome evaluation set contains 115 real ENA study descriptions from studies not in MGnify at the time, each describing samples from one biome; together they cover 16 GOLD ecosystem labels. The multiple-biome evaluation set contains 74 synthetic study descriptions, each generated from a pair of single-biome studies with different biomes (144 labels in total).

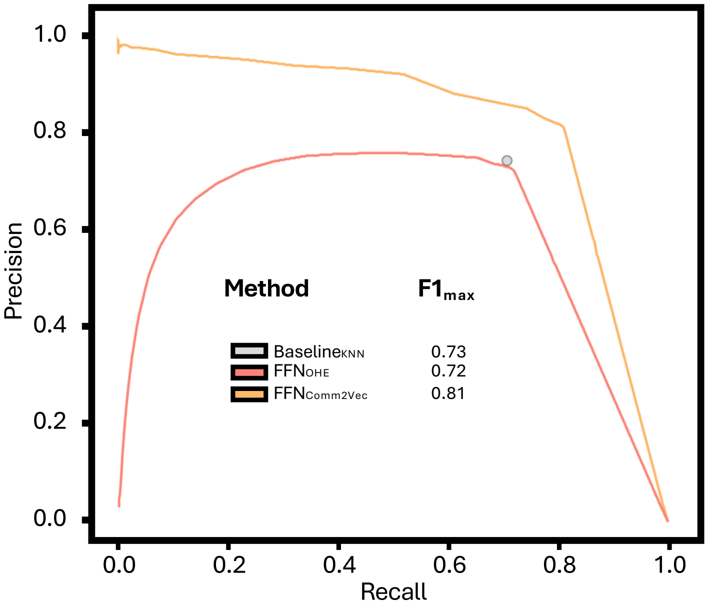


**Supplementary Figure 2. Precision–recall performance of taxonomy-based biome classification methods.** Precision–recall curves comparing the performance of taxonomy-based models using different feature representations and architectures. The baseline model ($Baseline_{knn}$, grey) employs one-hot encoded (OHE) taxonomic profiles classified with a k-nearest neighbors algorithm. The feed-forward neural network using OHE features ($FFN_{ohe}$, red) achieves comparable performance, while the network using Comm2Vec taxonomic embeddings (FFN_Comm2Vec, orange) substantially improves both precision and recall. The maximum F1 scores ($F1_{max}$) for each method are 0.73 ($Baseline_{knn}$), 0.72 ($FFN_{ohe}$), and 0.81 (FFN_Comm2Vec), demonstrating the advantage of embedding-based feature representations for biome classification.

**Supplementary Table 1.** Computational resource comparison between Trapiche, EXPERT and ONN4MST on 6,050 samples.

| | ONN4MST | Trapiche | EXPERT |
| --- | --- | --- | --- |
| SLURM jobs (n) | 27 | 1 | 3 |
| Total wall time (h) | 7.46 | 0.075 (4.5 min) | 0.021 (74 s) |
| Peak memory per job (GiB) | 22.2 | 34.0 | 3.4 |
| Reserved memory per job (GiB) | 36 | 76 | 32 |
| Memory × wall time (GiB·h) | 32.4 | 2.55 | 0.055 |
| Throughput (samples $h^{-1}$) | 811 | 80,667 | 294,324 |

All three tools processed the same 6,050-sample subset of the unseen evaluation dataset on CPU-only nodes. Trapiche ran as one job; ONN4MST ran as 27 jobs (13 preprocessing and 13 prediction jobs, one pair per shard of up to 500 samples, plus one input check). EXPERT ran as three jobs (building the count matrix, expert convert and expert search). Wall time and memory × wall time are summed over jobs; peak and reserved memory are the maximum over jobs. Memory × wall time uses each job’s peak memory. Memory is in GiB (2^30 bytes). Values are from SLURM job reports. EXPERT’s wall time includes building its input count matrix (36 s). Trapiche (v1.1.5) and EXPERT jobs ran on AMD EPYC 9555 nodes; ONN4MST jobs ran on other node types of the same cluster. In a separate scaling series on the same node type (one single-core job per input size, run alongside other jobs on shared nodes), Trapiche v1.1.5 took 29, 74, 102, 162, 230, 297, 350 and 418 s for 1, 500, 1,000, 2,000, 3,000, 4,000, 5,000 and 6,050 samples (37 s plus 0.063 s per sample; $R^2 = 0.999$), with peak memory between 33.2 and 33.9 GiB.

**Supplementary Table 2.** Benchmark performance of ONN4MST, EXPERT and Trapiche (taxonomy only, text only, and taxonomy + text), with paired differences.

| Method | Pair precision | Pair recall | Pair F1 | CAFA precision | CAFA recall | CAFA Fmax |
| --- | --- | --- | --- | --- | --- | --- |
| ONN4MST | 0.61 (0.46–0.70) | 0.32 (0.23–0.37) | 0.42 (0.32–0.47) | 0.78 (0.70–0.86) | 0.76 (0.68–0.83) | 0.77 (0.69–0.84) |
| EXPERT | 0.58 (0.43–0.67) | 0.36 (0.26–0.40) | 0.45 (0.34–0.49) | 0.77 (0.68–0.85) | 0.78 (0.69–0.85) | 0.78 (0.69–0.85) |
| Trapiche (Taxonomy) | 0.64 (0.52–0.71) | 0.47 (0.38–0.53) | 0.54 (0.45–0.59) | 0.79 (0.70–0.86) | 0.80 (0.73–0.86) | 0.79 (0.72–0.86) |
| Trapiche (Text) | 0.89 (0.77–0.98) | 0.45 (0.37–0.53) | 0.60 (0.51–0.68) | 0.92 (0.85–0.98) | 0.79 (0.73–0.85) | 0.85 (0.79–0.90) |
| Trapiche (Taxonomy + Text) | 0.87 (0.79–0.90) | 0.75 (0.67–0.85) | 0.80 (0.73–0.87) | 0.89 (0.81–0.94) | 0.82 (0.73–0.88) | 0.85 (0.77–0.91) |

| Comparison (A − B) | Pair F1 difference | P | CAFA Fmax difference | P |
| --- | --- | --- | --- | --- |
| EXPERT − ONN4MST | 0.03 (−0.03–0.06) | 0.46 | 0.01 (−0.01–0.02) | 0.54 |

| Comparison (A − B) | Pair F1 difference | P | CAFA Fmax difference | P |
| --- | --- | --- | --- | --- |
| Trapiche (Taxonomy) − ONN4MST | 0.12 (0.04–0.20) | 0.002 | 0.03 (−0.02–0.07) | 0.22 |
| Trapiche (Taxonomy + Text) − ONN4MST | 0.38 (0.31–0.49) | <0.001 | 0.08 (0.02–0.14) | 0.012 |
| Trapiche (Taxonomy) − EXPERT | 0.10 (0.03–0.19) | 0.006 | 0.02 (−0.01–0.05) | 0.26 |
| Trapiche (Taxonomy + Text) − EXPERT | 0.36 (0.29–0.49) | <0.001 | 0.07 (0.02–0.14) | 0.010 |
| Trapiche (Text) − EXPERT | 0.16 (0.06–0.31) | 0.002 | 0.08 (−0.01–0.19) | 0.10 |
| Trapiche (Text) − Trapiche (Taxonomy) | 0.06 (−0.04–0.18) | 0.18 | 0.06 (−0.04–0.16) | 0.23 |
| Trapiche (Taxonomy + Text) − Trapiche (Text) | 0.20 (0.13–0.28) | <0.001 | 0.00 (−0.07–0.05) | 0.99 |
| Trapiche (Taxonomy + Text) − Trapiche (Taxonomy) | 0.26 (0.20–0.36) | <0.001 | 0.06 (−0.01–0.11) | 0.080 |

Values are point estimates with 95% confidence intervals from 1,000 study-level bootstrap replicates, using the same replicates for every method. P values are two-sided bootstrap P values. Pair metrics are on 4,459 samples from 87 studies, and CAFA metrics on 5,244 samples from 91 studies. ONN4MST and EXPERT use a probability threshold of 0.5. Trapiche (Text) uses only the highest-probability label of Trapiche’s text classifier.

**Supplementary Table 3.** F1 score of Trapiche by study description length and experiment type.

| Reference | Subgroup | Samples (studies) | Taxonomy, all predictions | Taxonomy + Text, all predictions | Taxonomy + Text, score ≥ 0.01 (samples kept) |
| --- | --- | --- | --- | --- | --- |
| Benchmark | All | 4,459 (87) | 0.71 (0.60–0.79) | 0.85 (0.79–0.90) | 0.85 (0.79–0.91) (93.5%) |
| Benchmark | Description ≤ 20 words | 550 (23) | 0.53 (0.34–0.66) | 0.89 (0.74–0.97) | 0.92 (0.80–0.98) (82.5%) |
| Benchmark | Description 21–50 words | 1,898 (40) | 0.66 (0.46–0.80) | 0.81 (0.66–0.91) | 0.81 (0.64–0.91) (93.5%) |
| Benchmark | Description 51–100 words | 1,579 (15) | 0.83 (0.74–0.87) | 0.87 (0.76–0.97) | 0.87 (0.77–0.98) (97.2%) |
| Benchmark | Description > 100 words | 432 (9) | 0.75 (0.64–0.88) | 0.88 (0.81–0.97) | 0.89 (0.80–0.97) (94.4%) |
| MGnify annotations | All | 86,112 (970) | 0.63 (0.59–0.66) | 0.61 (0.56–0.66) | 0.73 (0.69–0.77) (80.9%) |
| MGnify annotations | Description ≤ 20 words | 13,434 (165) | 0.68 (0.56–0.76) | 0.59 (0.41–0.75) | 0.76 (0.62–0.85) (77.1%) |
| MGnify annotations | Description 21–50 words | 26,172 (342) | 0.65 (0.58–0.71) | 0.65 (0.56–0.73) | 0.75 (0.68–0.82) (81.1%) |
| MGnify annotations | Description 51–100 words | 23,131 (280) | 0.57 (0.49–0.64) | 0.64 (0.57–0.71) | 0.72 (0.66–0.79) (85.4%) |

| Reference | Subgroup | Samples (studies) | Taxonomy, all predictions | Taxonomy + Text, all predictions | Taxonomy + Text, score ≥ 0.01 (samples kept) |
|---|---|---|---|---|---|
| MGnify annotations | Description > 100 words | 23,375 (183) | 0.63 (0.57–0.68) | 0.56 (0.46–0.65) | 0.70 (0.62–0.77) (78.4%) |
| MGnify annotations | Amplicon | 69,376 (612) | 0.64 (0.59–0.68) | 0.58 (0.53–0.64) | 0.70 (0.66–0.74) (79.7%) |
| MGnify annotations | Assembly | 14,614 (309) | 0.58 (0.47–0.67) | 0.73 (0.62–0.83) | 0.85 (0.77–0.91) (85.0%) |
| MGnify annotations | Shotgun metagenomic reads | 1,332 (47) | 0.59 (0.48–0.81) | 0.87 (0.65–0.94) | 0.93 (0.78–0.98) (89.9%) |

F1 score on the *Ecosystem Category* and *Ecosystem Type* pairs of Figure 2a, defined as in Figure 3a, with 95% confidence intervals from 1,000 study-level bootstrap replicates within each subgroup. Taxonomy: Trapiche’s taxonomy-only prediction; Taxonomy + Text: the full prediction, for all predictions and for those with a score of at least 0.01. Benchmark: the 4,459-sample pair evaluation set of Figure 2 (Trapiche v1.1.5; all amplicon SSU rRNA data). MGnify annotations: the existing annotations of MGnify samples whose biome reaches a pair and which were not used to train the taxonomy model (as Supplementary Figure 5; Trapiche v1.1.3). Description length counts the words of the study title and abstract. Experiment types with fewer than ten studies (metatranscriptomic, mixed and unknown; 790 samples in total) are not shown; the benchmark has a single study with samples from more than one biome, so studies with several biomes could not be assessed.

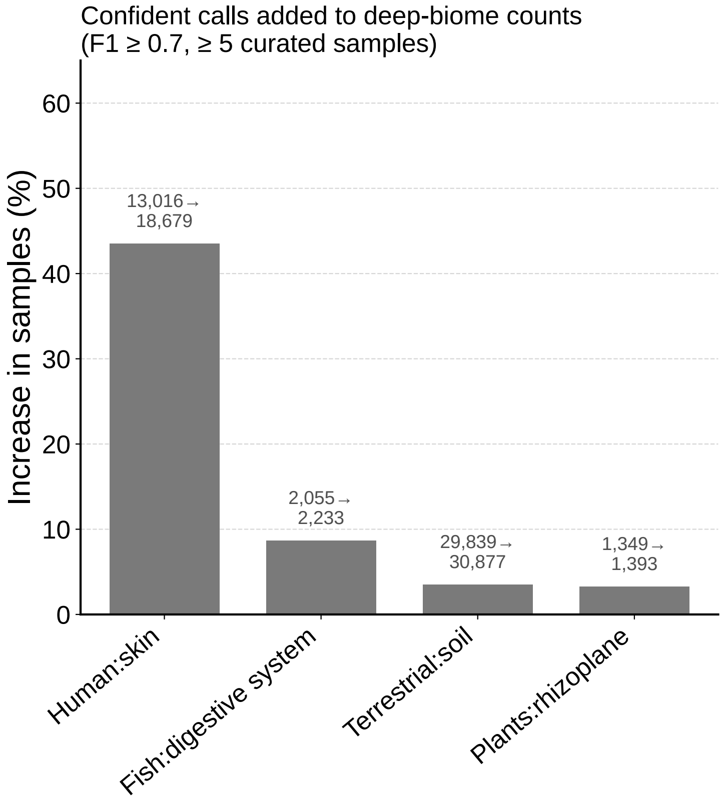


**Supplementary Figure 3. Biomes showing the highest relative increase in sample assignments after re-annotation with Trapiche.** Bar plot showing the percentage increase in confidently annotated samples (score ≥ 0.01) for selected biome terms compared with existing MGnify annotations. Only terms with a per-term F1 of at least 0.7 and at least five curated samples are shown. The x-axis indicates the biome term, and the y-axis shows the percentage change in sample count (% change). Biomes with the largest relative enrichment following Trapiche re-annotation are Human:skin (from 13,016 to 18,679 samples; +43.5%), Fish:digestive_system (from 2,055 to 2,233; +8.7%), Terrestrial:soil (from 29,839 to 30,877; +3.5%), and Plants:rhizoplane (from 1,349 to 1,393; +3.3%). The plot illustrates that Trapiche increases biome coverage, particularly across underrepresented environmental and host-associated categories.

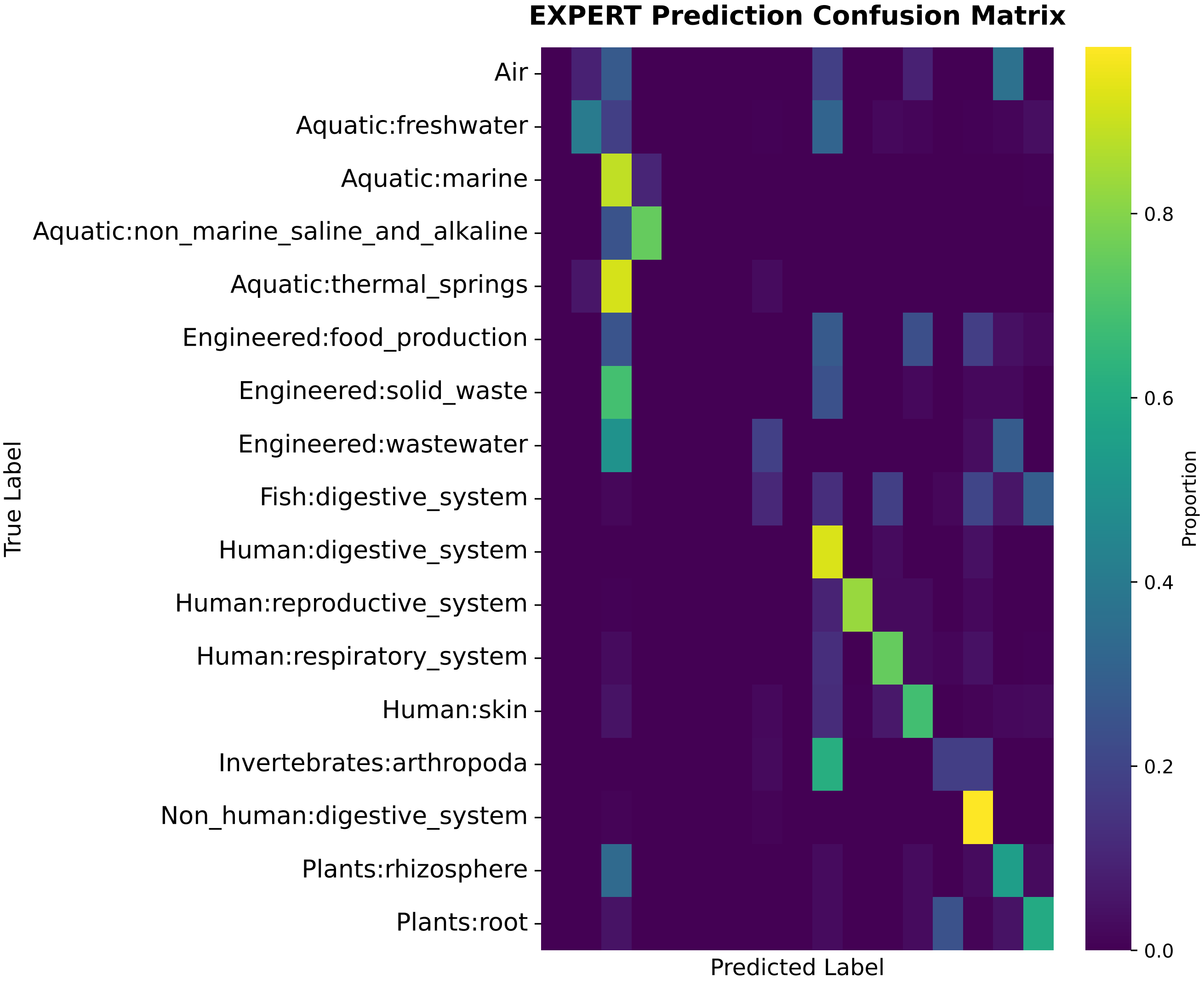


**Supplementary Figure 4. Evaluation of EXPERT.** Normalised confusion matrix of EXPERT (general model, threshold 0.5) on the 4,459-sample pair-metric evaluation set. Rows are true Ecosystem Category:Ecosystem Type pairs and sum to 1. Both axes represent identical biome categories; x-axis labels are omitted for clarity and are identical to the y-axis labels shown.

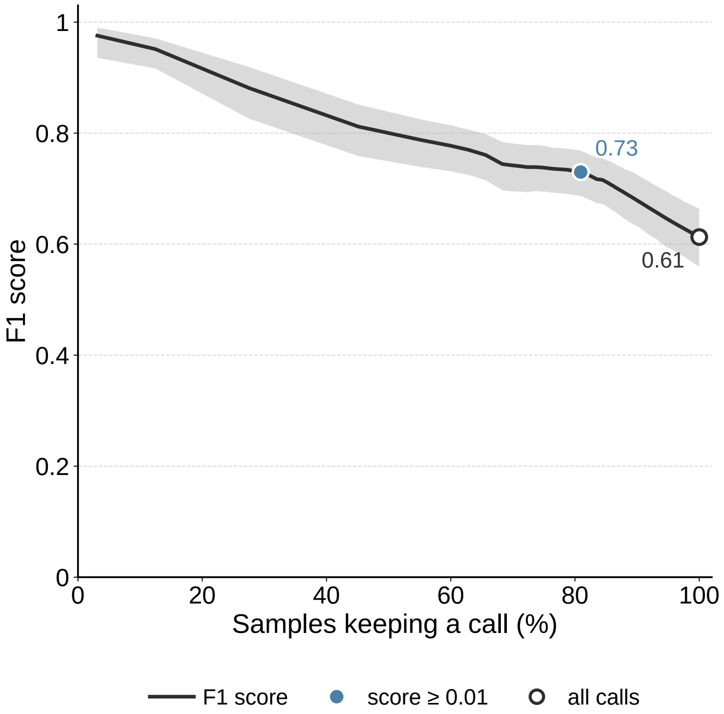


**Supplementary Figure 5. F1 score of Trapiche predictions against existing MGnify annotations.** F1 score on the *Ecosystem Category* and *Ecosystem Type* pairs of Figure 2a, defined as in Figure 3a, as predictions below an increasing score threshold are discarded. The reference is the existing biome annotation of 86,112 samples from 970 MGnify studies whose biome reaches a pair and which were not used to train the taxonomy model. The x-axis shows the percentage of samples that keep a prediction. The open circle marks all predictions (F1 0.61, 95% CI 0.56–0.66), and the filled circle marks a score threshold of 0.01 (F1 0.73, 0.69–0.77), which retained 80.9% of samples. The shaded band shows 95% confidence intervals from 1,000 study-level bootstrap replicates.

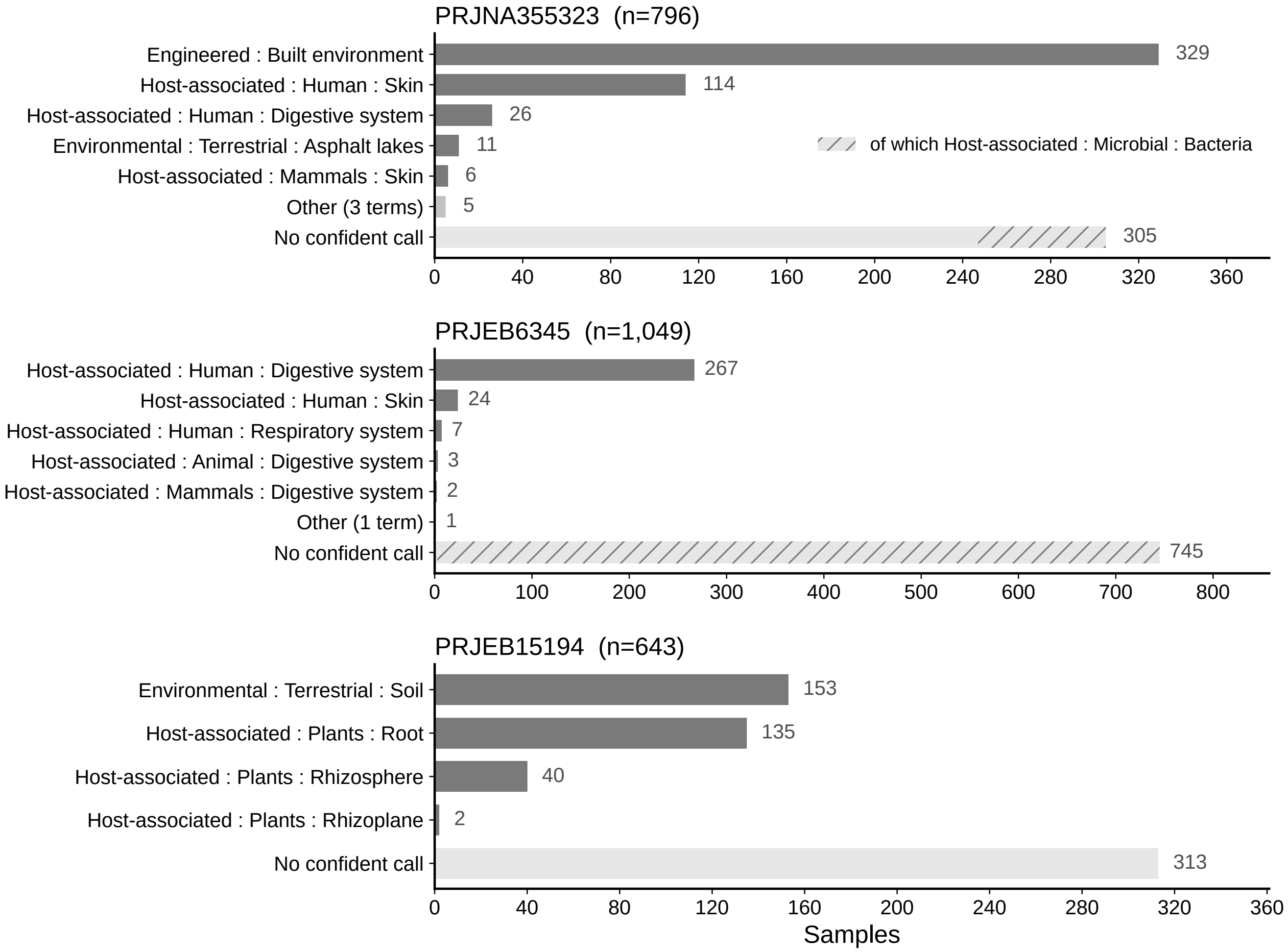


**Supplementary Figure 6. Biome annotations predicted by Trapiche for three representative metagenomic studies.** Bars show the number of samples confidently predicted (score $\geq 0.01$) in each biome; less frequent biomes are grouped as other. The bottom bar shows the samples without a confident prediction, in which the hatched section corresponds to predictions of *host_associated:microbial:bacteria*. PRJNA355323 (796 samples) corresponds to 16S rRNA sequencing data from Hong Kong household surfaces, residents’ skin, and indoor air. PRJEB6345 (1,049 annotated samples) represents the NeoM (Neonatal Microbiota) study, comprising microbial samples from pre-term infants, including faecal and skin swabs as well as incubator surfaces. PRJEB15194 (643 annotated samples) includes soil and rhizosphere samples collected across the life cycle of four Japanese rice cultivars. Together, these examples illustrate *Trapiche’s* ability to capture distinct biome contexts across diverse environmental and host-associated studies.

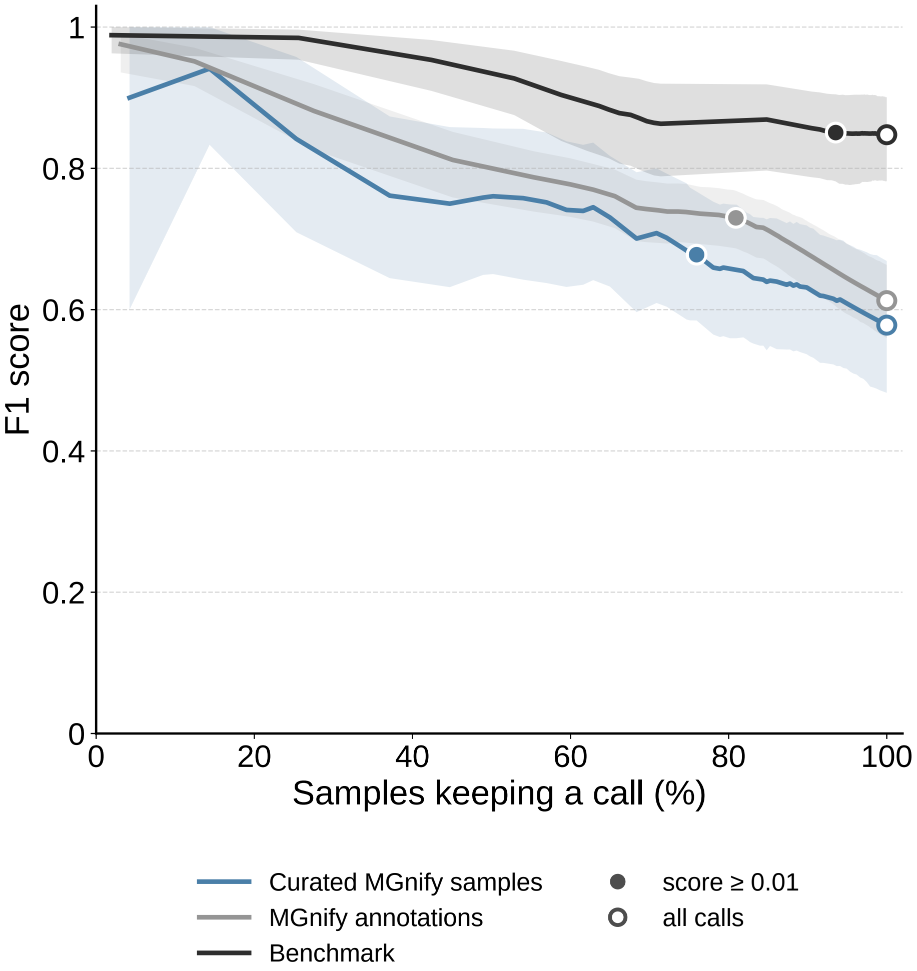


**Supplementary Figure 7. F1 score of Trapiche predictions as predictions below an increasing score threshold are discarded, on three references.** F1 score on the *Ecosystem Category* and *Ecosystem Type* pairs of Figure 2a, defined as in Figure 3a. The x-axis shows the percentage of samples that keep a prediction. Curated MGnify samples: the 237 manually curated samples of Figure 3a (60 studies). MGnify annotations: the existing annotations of 86,112 samples from 970 MGnify studies not used to train the taxonomy model, as in Supplementary Figure 5. Benchmark: the 4,459 samples (87 studies) of the pair evaluation of Figure 2, with Trapiche v1.1.5 predictions. Open circles mark all predictions and filled circles a score threshold of 0.01, which kept 75.9%, 80.9% and 93.5% of samples, with F1 scores of 0.58 and 0.68, 0.61 and 0.73, and 0.85 and 0.85 (all predictions and score ≥ 0.01, respectively). Shaded bands show 95% confidence intervals from 1,000 study-level bootstrap replicates.
